# Operational configurations link neural information dynamics to behavior

**DOI:** 10.64898/2026.12.18.775229

**Authors:** Chantal Oderbolz, Martin Meyer, Joan Orpella

## Abstract

How the brain generates successful behavior depends not only on what information it represents, but also the operations that act on this information. Here, we combined magnetoencephalography (MEG) with information decomposition to characterize the computational architecture of the cortex and how it is deployed during active cognition. We show that the cortex exhibits an intrinsic computational architecture that tightly follows its structural, functional and temporal organization, with synergistic and redundant information systematically distributed along the sensorimotor-association axis. Using speech perception as a model system for active cognition, we reveal that information processing is dynamically reconfigured along the right superior temporal gyrus, with gamma and alpha activity supporting complementary modes of information transformation and transfer. These frequency-specific dynamics are organized into low-dimensional configurations of coordinated information-processing operations that are highly consistent across individuals. Importantly, the fidelity of these configurations is associated with perceptual and decision-making performance. Together, these findings establish coordinated operational configurations as a fundamental level of organization in neural information processing, providing a framework for understanding the computational principles that link neural activity to cognition and behavior.

## Introduction

Neural information processing can be understood as a set of operations performed on representations of the internal and external environment to guide behavior. One way to infer these operations is by characterizing the spatiotemporal dynamics of neural information - that is, how information is distributed within and across interacting neuronal populations, and how this distribution changes over time ^1–3^ (**Fig. 1AB**).

**Figure 1.**
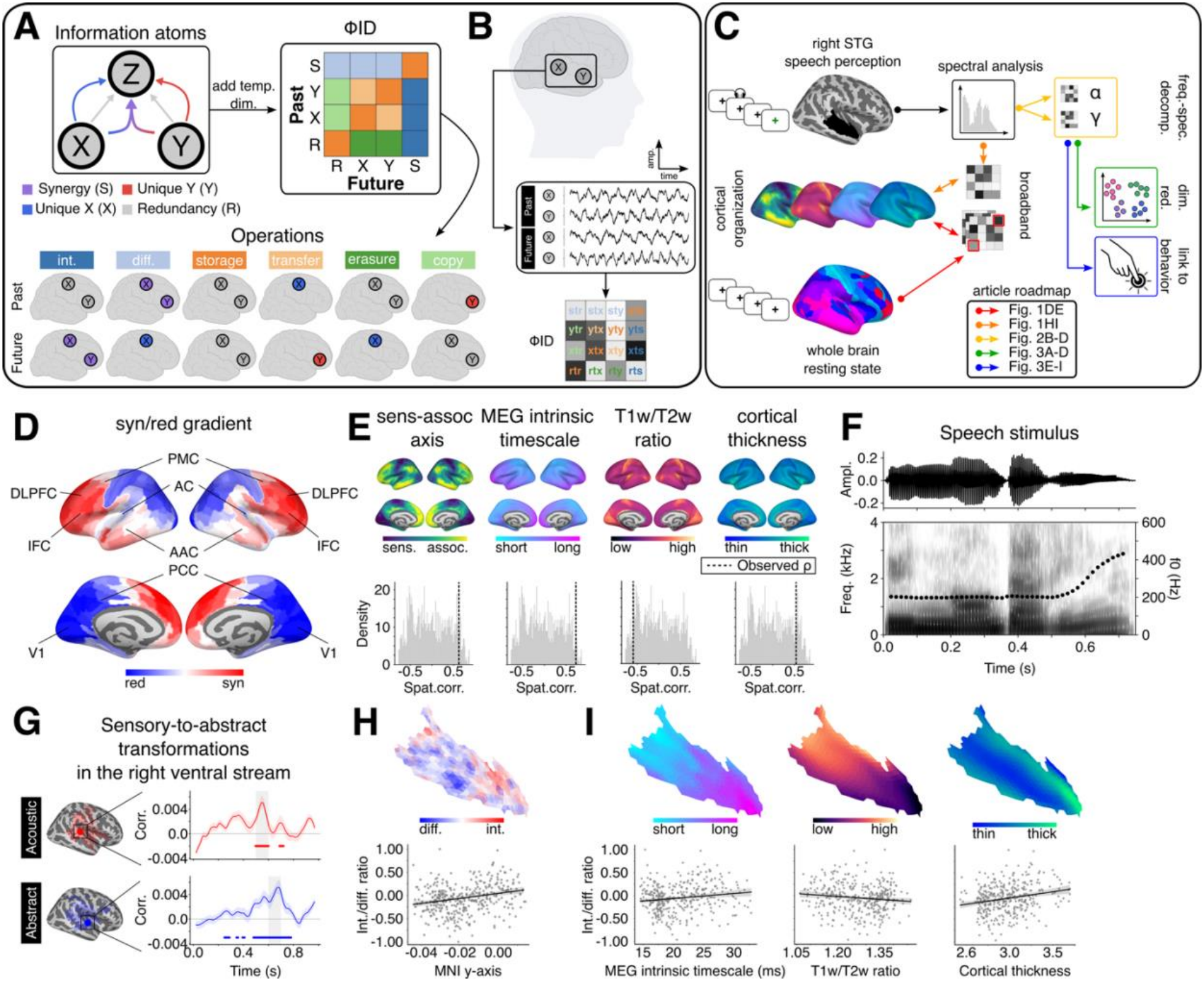
Information-processing operations and their cortical organization. **(A)** Characterizing neural dynamics using information theory. Information-processing operations emerge from how information is distributed within and across interacting neuronal populations over time. Information theory provides a natural framework for characterizing these distributions by distinguishing between redundant, unique, and synergistic information atoms (top left). Redundancy refers to information shared between brain regions X and Y (gray), whereas unique information is available in one region but not the other (red/blue). Synergy refers to information that becomes available only when considering the regions jointly (purple). Changes in the distribution of these information atoms from past to future (top right) reveal distinct information-processing operations: *integration, differentiation, storage, transfer, erasure*, and *copy* (bottom; color-coded throughout). For example, information unique to region Y in the past may become redundantly shared between brain regions X and Y in the future, indicating that this information has been *copied*. These information dynamics are formally characterized by *Integrated Information Decomposition* (ΦID; top right). **(B) ΦID analysis principle**. At the heart of ΦID are two interacting brain regions and their corresponding neural time series. ΦID decomposes the information shared between the system’s past and future states - the time-delayed mutual information (TDMI) - into redundant, unique, and synergistic components (see **Methods**). This decomposition yields 16 information atoms belonging to six distinct operational classes. **(C) Article overview**. We apply ΦID to resting-state and task-related neural activity, subsequently examining the relationship between information-processing dynamics and established principles of cortical organization, the dynamics’ low-dimensional organization, and their relationship to behavior. **(D) Resting-state computational architecture**. A rank-based redundancy-to-synergy gradient derived from resting-state neural dynamics revealed a distinct spatial organization reflecting the cortex’s intrinsic computational architecture. Redundancy (blue) predominates in sensory and motor regions, whereas synergy predominates in prefrontal and association regions (red). **(E) Linking computational architecture to cortical organization**. Using spatial null models to account for spatial autocorrelation (bottom), we found that the cortex’s intrinsic architecture is closely associated with the sensorimotor-association axis (ρ = 0.66, *p*_*spin*_ = .005), intracortical myelin content (ρ = -0.64, *p*_*spin*_ < .001), cortical thickness (ρ = 0.56, *p*_*spin*_ = .01), and intrinsic neural timescales (ρ = 0.79, *p*_*spin*_ = .01) (top). **(F) Speech stimulus**. In the speech perception task, participants listened to single words intoned as either questions or statements, and classified them according to their communicative intent. An example stimulus (intoned as a question) is shown as a waveform (top) and spectrogram (bottom). Fundamental frequency (f0) contours (black dots overlaid on the spectrogram), a key cue to communicative intent, were manipulated to create a seven-step equally spaced continuum between the two extremes. **(G) Ventral stream transformations**. Oderbolz et al. (2026) ^5^ found that inferring a speaker’s communicative intent involves sensory-to-abstract representational transformations along the right auditory ventral stream. Acoustic representations of f0 emerged early in the pSTG followed by abstract linguistic representations in the aSTG. Here, we investigated how the brain deploys and organizes information-processing operations during speech perception in relation to these transformations. **(H) Operational properties of the right STG**. A posterior-to-anterior gradient towards increasingly integrative information-processing dynamics along the right STG underlies the sensory-to-abstract representational hierarchy (*r* = 0.25, *p*_*FDR*_ < .001). **(I)** This operational gradient is associated with the STG’s structural (intracortical myelin content (r = -0.13, *p*_*FDR*_ = .02) (middle), cortical thickness (*r* = 0.22, *p*_*FDR*_ < .001) (right)) and temporal properties (intrinsic neural timescales (*r* = 0.15, *p*_*FDR*_ = .005) (left)). Shaded areas in (G), (H) and (I) reflect the standard error of the mean.

Recent studies of neural information dynamics at rest have revealed an intrinsic computational architecture of the cortex, characterized by regional propensities for synergistic and redundant information processing ^1^. The spatial organization of these propensities closely aligns with the cortex’s macroscale functional and structural organization, evolutionary cortical expansion, and the expression of human-enriched genes ^1,4^, suggesting that synergy and redundancy constitute fundamental computational properties of the human brain.

Here, we ask how this intrinsic computational architecture is dynamically deployed to support cognition and, ultimately, behavior (**Fig. 1C**). We first extend previous work by showing that regional propensities for synergistic and redundant information processing are related to intrinsic neural timescales, i.e. the autocorrelation of neural activity, and variation in gray and white matter structure. These findings reveal that the computational architecture of the cortex is organized not only across space but also across time, suggesting that intrinsic information dynamics reflect latent computational capacities that shape how information is processed during cognition.

We then turn to speech perception as a model system to investigate how these latent capacities are engaged during cognition to support behavior. We show that the transformation of sensory cues into abstract representations along the posterior-to-anterior axis of the right superior temporal gyrus is paralleled by a spatial gradient of increasing synergistic integration. Importantly, this task-evoked operational gradient aligns with the intrinsic spatiotemporal organization of this cortical region, with increasing engagement in integrative operations associated with longer intrinsic timescales as well as distinct gray- and white-matter properties. These findings suggest that the operations recruited during active cognition may be shaped by the temporal and structural properties of the cortical systems that implement them. Next, we characterize the broader repertoire of information-processing operations recruited during speech perception. We demonstrate that successful perception depends not on isolated operations, but on coordinated, low-dimensional operational configurations instantiated through distinct frequency channels. Critically, these operational configurations are consistently expressed across individuals and their organization is systematically related to behavioral performance.

## Results

### Intrinsic information dynamics reveal the computational architecture of the cortex

We first characterized the brain’s intrinsic computational architecture and its relationship to established principles of cortical organization. For this purpose, we applied *Integrated Information Decomposition* (ΦID)^2^ to resting-state magnetoencephalography data to quantify regional propensities for synergistic and redundant information processing across the cortex (**Fig. 1A-C, Fig. S1&2**; **Methods**). We then derived a rank-based redundancy-to-synergy gradient reflecting the balance between these two forms of information processing. Consistent with previous findings from hemodynamic recordings ^1^, this gradient revealed a marked spatial organization, with redundancy predominating in primary sensory and motor cortex and synergy in associative and prefrontal regions (**Fig. 1D**).

We next examined how this computational gradient relates to established functional and structural features of cortical organization (**Fig. 1C**). The redundancy-to-synergy gradient closely aligned with the sensorimotor-association axis (ρ = 0.66, *p*_*spin*_ = .005; **Fig. 1E**), with multi- and transmodal regions exhibiting greater synergy and unimodal regions greater redundancy. This functional organization was mirrored by systematic variation in cortical neuroanatomy: regions with a stronger intrinsic bias toward synergy exhibited less intracortical myelination (ρ = -0.64, *p*_*spin*_ < .001) and greater cortical thickness (ρ = 0.56, *p*_*spin*_ = .01) (**Fig. 1E**).

Importantly, this computational architecture was also related to the intrinsic *temporal* organization of the cortex. Regions with a greater propensity for synergy exhibit longer intrinsic neural timescales (ρ = 0.79, *p*_*spin*_ = .01; **Fig. 1E**), suggesting that regional differences in information-processing dynamics may extend beyond spatial organization to temporal windows over which neural activity is integrated. Together, these findings reveal an intrinsic computational architecture organized both across space and time, with regional propensities for synergistic and redundant information processing systematically related to cortical hierarchy, anatomy, and temporal dynamics.

### The operational, structural, and temporal properties of the right STG underlie sensory-to-abstract transformations

Speech perception requires transforming sensory cues into abstract representations that support behavior, a fundamental computation shared across cognitive domains ^6–9^. We previously demonstrated that inferring a speaker’s communicative intent relies on such a transformation along the right auditory ventral stream (**Fig. 1FG**) ^5^. Specifically, acoustic representations of fundamental frequency (f0), a key cue to communicative intent ^10^, emerge early in the posterior superior temporal gyrus (pSTG), whereas abstract linguistic representations emerge later in the anterior STG (aSTG). The fidelity of this sensory-to-abstract transformation predicts listeners’ ability to infer communicative intent. Here, we asked whether this representational hierarchy is accompanied by a corresponding organization of synergistic information-processing operations, and whether these operations are related to intrinsic structural and temporal properties of the underlying cortex.

To address this, we quantified the relative engagement of integrative (*rts, xts, yts*) and differentiating (*str, stx, sty*) information-processing operations along the posterior-to-anterior axis of the right STG (**Methods**). We found a spatial gradient in the balance between these operations, with integration becoming increasingly prominent toward the aSTG (*r* = 0.25, *pFDR* < .001; **Fig. 1H**). Thus, the previously identified posterior-to-anterior progression from sensory to abstract representations is paralleled by a spatial transition from differentiation toward integration.

In turn, this task-evoked operational gradient was systematically related to the intrinsic temporal and neural architecture of the underlying cortex. Greater engagement in integrative operations was associated with longer intrinsic neural timescales (*r* = 0.15, *pFDR* = .005), reduced myelination (*r* = -0.13, *pFDR* = .02), and increased cortical thickness (*r* = 0.22, *pFDR* < .001; **Fig. 1I**). Together, these findings reveal a correspondence between the representational, operational, temporal, and structural organization of the right STG, suggesting that the operations harnessed for information processing during active cognition may be shaped by intrinsic properties of the cortical regions that implement them.

### Speech perception dynamically reconfigures the brain’s intrinsic computational architecture

Having established the relationship between intrinsic cortical architecture and task-evoked information integration, we next examined how speech perception engages the broader repertoire of information-processing operations captured by ΦID. We define an *operational profile* as the coordinated pattern of information-processing expressed within a neural system (see **Glossary**). To determine whether speech perception is associated with a distinct operational profile, we first tested a classifier’s ability to discriminate resting-state from task-evoked activity using the corresponding ΦID decompositions between pSTG and aSTG (**Fig. S3**).

The specific operational profile expressed during speech perception was perfectly distinguishable from that observed at rest across participants (ROC-AUC = 1.0; **Fig. 2A**). This distinction was accompanied by widespread changes across the ΦID repertoire, with all 16 information atoms exhibiting significant increases or decreases relative to rest and surrogate data (**Fig. S4&5**). Together, these findings demonstrate that speech perception is associated with a marked reconfiguration of intrinsic information-processing dynamics, extending across the full repertoire of ΦID operations.

**Figure 2.**
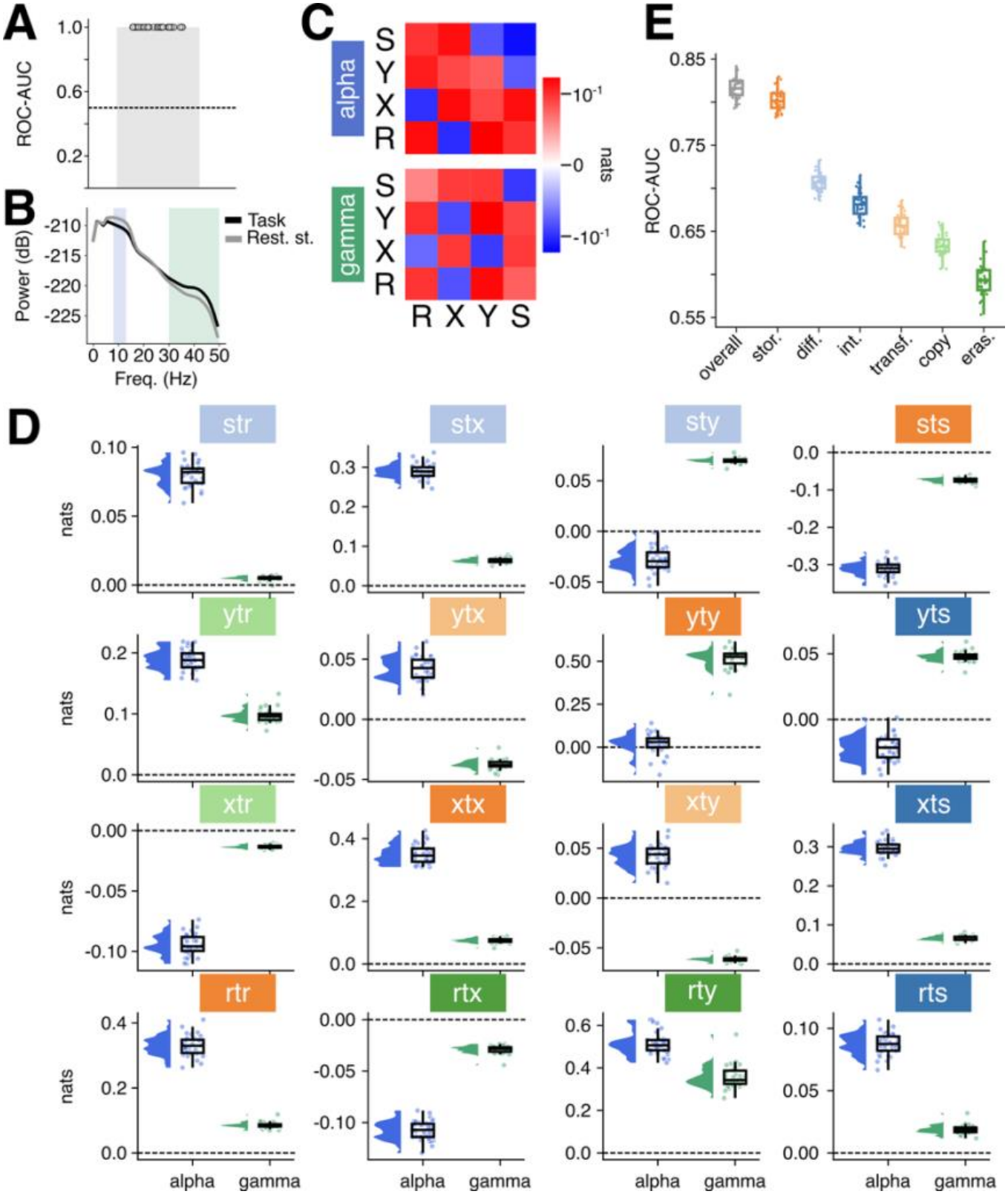
Frequency-specific information-processing dynamics during speech perception (A) Decoding cognitive state from information dynamics. We trained a classifier and tested its ability to discriminate resting-state from task-evoked activity based on the corresponding ΦID decompositions of neural dynamics between pSTG and aSTG. The plot shows that the operational profiles at rest and during speech perception are perfectly distinguishable from one another across participants (ROC-AUC = Receiver Operating Characteristic Area Under the Curve; chance level = 0.5). **(B) Spectral analysis**. Comparison of spectral power (in decibels, dB) between resting-state and speech perception revealed significant differences in alpha (8-13 Hz) and low gamma (30-50 Hz) activity, motivating separate ΦID analyses. **(C–D) Frequency-specific information processing operations**. ΦID decompositions of alpha- and gamma-band activity revealed distinct patterns of information-processing dynamics. The contributions of individual ΦID atoms revealed both shared and frequency-specific operational characteristics, pointing to complementary processing modes: gamma preferentially engaged operations associated with the transformation of informational structure, whereas alpha favored operations associated with information transfer between regions. Each subpanel shows the data distribution using boxplots (right) and kernel density estimates (left). **(E) Decoding frequency-specific operational profiles**. We trained a classifier and tested its ability to discriminate alpha- and gamma-band activity based on their corresponding (full or partial) ΦID decompositions. Considering all operational classes yielded high decoding performance (gray; chance level = 0.5), indicating that the two frequency regimes are reliably distinguishable. Analyses restricted to individual operational classes identified *storage* (dark orange), *differentiation* (light blue), *integration* (dark blue), and *transfer* (light orange) as the strongest discriminators between frequency bands.

### Distinct frequency bands support complementary operational profiles

Motivated by extensive evidence linking neural oscillations at different frequencies to distinct aspects of cognition ^11–14^, we next asked whether the operational profiles recruited during speech perception differ across neural frequency bands. First, we compared the spectral characteristics of resting-state and task-evoked activity across canonical frequency bands (**Methods**). This analysis identified significant differences in alpha (8-13 Hz) and low gamma (30-50 Hz) activity between rest and speech perception (alpha: *t*(33)=- 5.98, *p*_FDR_<.001; gamma: *t*(33)=9.73, *p*_FDR_<.001; **Fig. 2B**), motivating separate ΦID analyses of these frequency regimes.

The resulting operational profiles revealed markedly distinct information-processing signatures in alpha and gamma. Although both frequency bands engaged a broad repertoire of operations, their relative contributions suggested complementary information-processing modes. Broadly, gamma was characterized by operations associated with the dynamic reorganization of information, whereas alpha preferentially engaged operations supporting its redistribution between regions (**Fig. 2D, Fig. S6**).

In the gamma band, a prominent feature was the suppression of synergistic storage (*sts*), indicating reduced persistence of synergistic information over time (**Fig. 2D**). This was accompanied by enhanced integration and differentiation, particularly in operations involving the anterior STG (yts, sty), consistent with the repeated formation and differentiation of synergistic information. Moreover, weaker suppression of synergistic storage was associated with a shift in the operational balance toward differentiation (*r* = 0.60, *p*_FDR_<.001). Together, these findings suggest that gamma-band processing favors the dynamic formation and reorganization of synergistic information rather than its sustained maintenance.

Despite reduced synergistic storage in gamma, other forms of information storage were enhanced, including information unique to pSTG (*xtx*) and aSTG (*yty*), as well as information redundant across the two regions (*rtr*). In contrast, bidirectional information transfer (*xty, ytx*) was suppressed. In fact, gamma dynamics exhibited a pronounced directional asymmetry: information copying from aSTG to pSTG (*ytr*) was enhanced, whereas copying in the opposite direction (*xtr*) was suppressed. Similarly, information erasure was enhanced in pSTG (*rty*) but suppressed in aSTG (*rtx*). Thus, gamma-band dynamics combined the maintenance of unique and shared information with reduced interregional transfer and enhanced synergistic turnover.

Alpha-band dynamics exhibited a contrasting operational profile, dominated by enhanced bidirectional information between pSTG and aSTG (*xty, ytx*; **Fig. 2D**). This was accompanied by reduced integration and differentiation involving aSTG (*yts, sty*), suggesting a relative preference for exchanging information between regions rather than transforming its synergistic structure. Nevertheless, alpha shared the directional asymmetry observed in gamma: copying from aSTG to pSTG (*ytr*) and erasure from pSTG (*rty*) were enhanced, whereas copying from pSTG to aSTG (*xtr*) and erasure from aSTG (*rtx*) were suppressed. These operations also exhibited systematic relationships, with stronger suppression of aSTG erasure associated with greater pSTG erasure (*r* = −0.31, *p*_FDR_ = .011), while the two copying operations were positively correlated (*r* = 0.40, *p*_FDR_ = .001). Together, these findings suggest that alpha-band dynamics preferentially support the redistribution of information between regions, contrasting with the greater emphasis on synergistic transformation observed in gamma.

To establish whether these differences collectively distinguish the two frequency regimes, we trained a classifier to discriminate alpha- and gamma-band activity using their respective ΦID decompositions. The operational configurations were reliably distinguishable (ROC-AUC = 0.82; **Fig. 2E**, gray boxplot). Classification based on individual operational classes further identified *storage* (ROC-AUC = 0.8), *differentiation* (ROC-AUC = 0.71), *integration* (ROC-AUC = 0.68), and *transfer* (ROC-AUC = 0.66) as the strongest discriminators between frequency bands (**Fig. 2E**). These results demonstrate that speech perception engages frequency-specific operational configurations, with alpha and gamma exhibiting distinct yet complementary modes of information processing.

### Speech perception engages reproducible, low-dimensional operational configurations

The preceding analyses revealed distinct frequency-specific profiles of information-processing operations during speech perception. We next tested whether these operations vary independently or are organized into coordinated configurations (see **Glossary**). We performed principal component analysis (PCA) for each participant and frequency band to characterize the dimensionality and internal organization of the ΦID repertoire. We then assessed the reproducibility of these configurations across individuals by computing pairwise cosine similarities between corresponding PC loading vectors (**Methods**).

In both alpha and gamma, information-processing dynamics exhibited a pronounced low-dimensional organization, with the first four principal components accounting for ∼80-90% of the variance (**Fig. 3A**). The variance explained by these components was remarkably consistent across participants, suggesting a shared dimensional structure underlying speech perception. Importantly, the principal components did not simply recapitulate the ΦID taxonomy. Instead, relationships among their loadings reveal coherent groupings of information atoms spanning different operational classes (**Fig. 3CD, Fig. S7**), implying that speech perception engages coordinated configurations of operations rather than modulating individual operations independently. This operational organization stood in stark contrast with that observed at rest, where the PC loading vectors closely reflected the canonical ΦID taxonomy (**Fig. S8**). Thus, the low-dimensional structure of information dynamics during speech perception was not merely a reflection of the underlying decomposition, but exhibited a distinct organization elicited by active cognition. Critically, these task-related configurations were highly reproducible across participants, as evidenced by the similarity of their principal component structures (**Fig. 3B**). Together, these findings reveal that speech perception engages low-dimensional, frequency-specific configurations that combine distinct information-processing operations into reproducible patterns across individuals.

**Figure 3.**
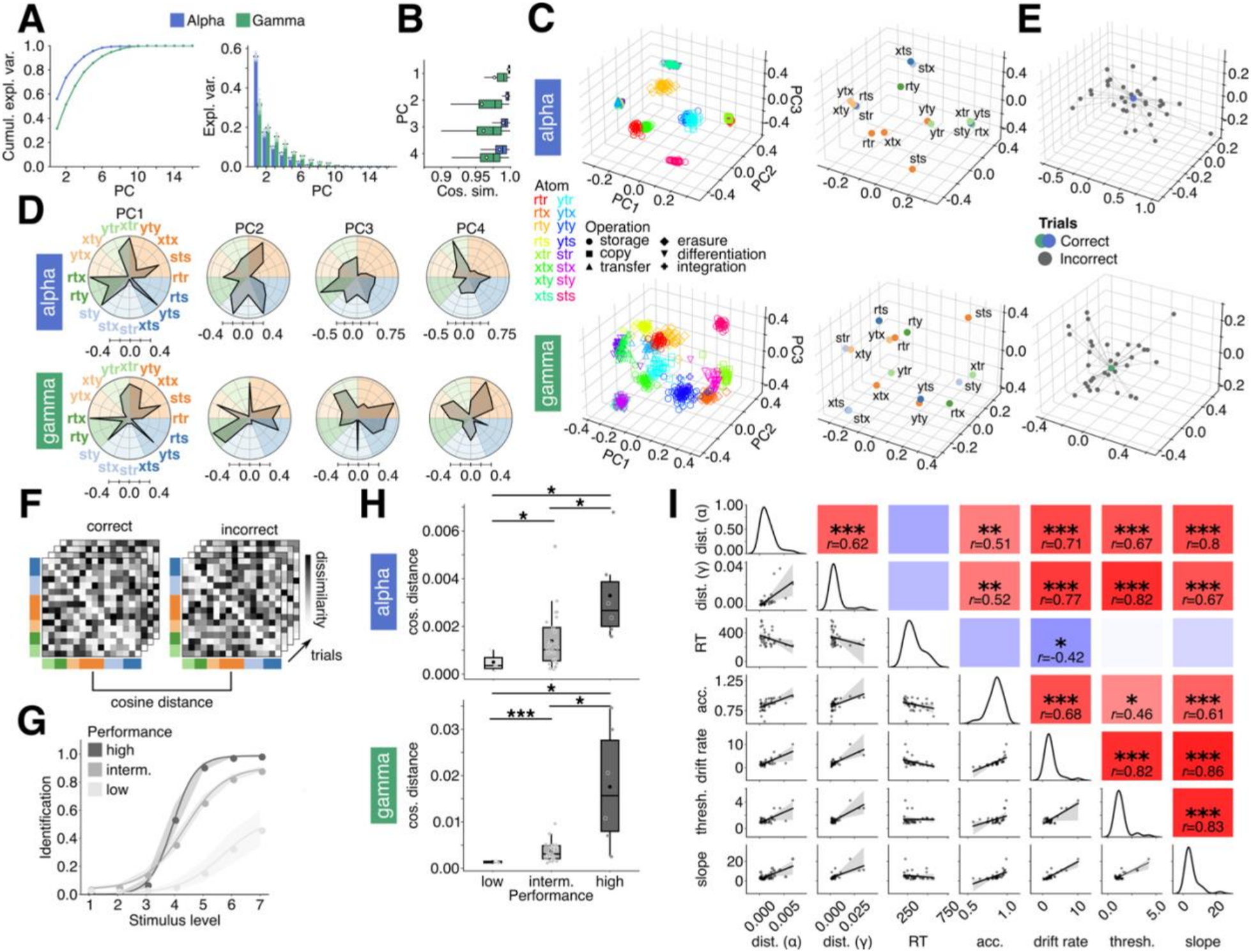
Low-dimensional operational configurations and their relationship to behavior. **(A)** Information dynamics converge onto a low-dimensional space. A principal component analysis applied to each participant’s frequency-specific ΦID decompositions revealed that the first four principal components explain most of the variance (80-90%) in both alpha and gamma (left: cumulative explained variance; right: explained variance). This suggests that the operational profiles associated with each frequency regime exhibit a low-dimensional organization (see *Operational configurations* in **Glossary) (B) Consistency of low-dimensional operational configurations across participants**. We assessed the consistency of these configurations across individuals by computing pairwise cosine similarities between corresponding PC loading vectors. The high similarities indicate a shared low-dimensional structure across participants. **(C) Low-dimensional operational configurations**. Three-dimensional representations of operational configurations at the individual (left) and group (right) levels. Information atoms formed coherent groupings that extended across operational classes, suggesting that speech perception engages coordinated configurations of information-processing operations. In the individual-level representation, information atoms are coded by color and operational classes by marker shape. In the group-level representation, operational classes are color-coded. **(D) Group-level operational configurations represented by polar plots**. Principal component loadings for the first for components in alpha (top) and gamma (bottom), illustrating how individual atoms contribute to the dominant dimensions of operational organization. **(E) Operational configurations associated with correct and incorrect trials**. For each frequency band, we projected participant-wise incorrect trials (gray dots) into the low-dimensional PCA space defined by participant-wise correct trials (blue/green dots). The former’s deviation from correct trial configurations was quantified using Mahalanobis distance, with greater distances indicating higher configurational fidelity. The greater this configurational fidelity was, the better for behavioral performance (see **Fig. S10) (F) Configurational fidelity based on representational dissimilarity**. We additionally characterized configurational fidelity as the cosine distance between dissimilarity matrices derived from the ΦID decompositions of correct and incorrect trials. **(G) Perceptual sensitivity across performance levels**. Psychometric functions differed according to participants’ categorization accuracy (high: > 95%, intermediate: < 95% & > 75%, low: < 75%), with steeper functions indicating greater perceptual sensitivity. **(H) Relationship between configurational fidelity and perceptual sensitivity**. Cosine distances between correct- and incorrect-trial operational configurations as computed in (F) were systematically related to perceptual sensitivity in both alpha and gamma. High performers showed greater cosine distances compared to intermediate (alpha: *t*(5.90) = 2.3, *p*_*FDR*_ = .03; gamma: *t*(5.06)=2.64, *p*_*FDR*_ = .02) and low performers (alpha: *t*(6.02) = 3.33, *p*_*FDR*_ = .02; gamma: *t*(5.01) = 3.07, *p*_*FDR*_ = .02). Intermediate performers showed greater cosine distances compared to low performers (alpha: *t*(5.89) = 2.48, *p*_*FDR*_ = .03; gamma: *t*(23.67) = 5.13, *p*_*FDR*_ < .001). **(I) Relationships between operational configurations and behavioral performance**. Configurational fidelity (i.e., dist. (α) and dist. (γ) as computed in (F)) was significantly associated with multiple dimensions of behavioral performance, including categorization accuracy (% correctly classified trials), perceptual sensitivity (psychometric slope), evidence accumulation (drift rate), and decision threshold. Pearson correlation coefficients and significance levels are indicated in the upper triangle; corresponding scatterplots are shown in the lower triangle; the diagonal shows the kernel density estimate for each configurational fidelity and behavioral measure (\**p*_*FDR*_ < .05, ** *p*_*FDR*_ < .01, ** *p*_*FDR*_< .001). Shaded areas in (G) reflect the standard error of the mean. Shaded areas in (I) reflect the 95% bootstrap confidence intervals around the fitted regression lines.

### Operational configuration fidelity predicts perceptual performance

Having established that speech perception engages reproducible, frequency-specific operational configurations, we next asked whether configuration fidelity (see **Glossary**) predicts behavioral performance. This question was motivated by the absence of significant differences in the magnitude of individual information atoms between correct and incorrect trials (**Fig. S9**). This observation suggests that successful speech perception does not depend on the strength of any single information-processing operation. Rather, we reasoned that behavioral success may be contingent on how these operations are coordinated into low-dimensional configurations. We therefore tested whether successful perception is associated with the preservation of a canonical pattern of information-processing operations, and whether deviations from this organization relate to differences in perceptual and decision-making performance. We quantified configurational fidelity separately for alpha and gamma using two complementary approaches. First, we measured the cosine distance between the dissimilarity matrices derived from the ΦID decompositions of correct and incorrect trials (**Fig. 3F**). Second, we projected incorrect trials into the low-dimensional PCA space defined by correct trials and quantified their deviation using Mahalanobis distance (**Fig. 3E**; **Methods**). We then related these measures of configurational fidelity to behavioral performance.

Configurational fidelity was strongly associated with perceptual and decision-making performance in both frequency bands (**Fig. 3GHI**). Participants exhibiting greater fidelity showed higher perceptual sensitivity, indexed by the slope of the psychometric function (alpha: *r* = 0.70, *p*_*FDR*_ < .001; gamma: *r* = 0.67, *p*_*FDR*_ < .001; **Fig. G**), higher evidence accumulation rates, as indexed by the drift rate (alpha: *r* = 0.71, *p*_*FDR*_ < .001; gamma: *r* = 0.77, *p*_*FDR*_ < .001), and higher decision thresholds (alpha: *r* = 0.67, *p*_*FDR*_ < .001; gamma: *r* = 0.82, *p*_*FDR*_ < .001). Greater fidelity was also associated with greater categorization accuracy (alpha: *r* = 0.51, *p*_*FDR*_ = .004; gamma: *r* = 0.52, *p*_*FDR*_ = .003; (**Fig. HI**). Thus, individual differences in operational configuration fidelity were systematically related to multiple dimensions of behavioral performance.

Consistent with these relationships, incorrect trials occupied distinct positions within the low-dimensional operational space defined by successful perception. In both alpha and gamma, incorrect trials exhibited substantial displacement from the correct-trial configuration, with the magnitude of this displacement associated with behavioral performance (**Fig. S10**).

Together, these findings link the organization of neural information dynamics across spatial, temporal, and operational scales to behavior, implying that the coordinated deployment of information-processing operations through distinct frequency channels is a defining feature of successful speech perception.

## Discussion

A central purpose of neural information processing is to guide behavior. Here, we investigated how the brain deploys and organizes information-processing operations in pursuit of this goal. First, we show that the cortex exhibits an intrinsic computational architecture, closely related to its structural, functional, and temporal organization. Against this background, information-processing dynamics during speech perception are markedly reconfigured, with gamma and alpha exhibiting distinct yet complementary modes of information processing. Crucially, operations within each band form coordinated, low-dimensional configurations that are remarkably consistent across individuals and systematically related to perceptual and decision-making performance. Together, these findings extend our understanding of neural computation beyond representations to the operations through which information is processed, and identify operational configurations as a novel, behaviorally relevant level of analysis.

An extensive body of work has established that spontaneous neural activity is organized into coherent networks that reflect the brain’s functional architecture and contribute to cognition and behavior ^15–17^. Our findings extend this perspective beyond functional connectivity, revealing a spatially organized architecture of intrinsic information-processing propensities. Consistent with previous hemodynamic results ^1,4^, we observed a pronounced distinction between sensory and motor regions - characterized by a greater propensity for redundancy - and association and prefrontal regions - characterized by a greater propensity for synergy. These computational propensities closely followed fundamental principles of cortical organization: regions exhibiting greater synergy occupied higher positions along the sensory-association axis, showed reduced intracortical myelin and greater cortical thickness, and also tended to exhibit longer intrinsic neural timescales. Together, these relationships suggest that the cortex’s intrinsic computational architecture is closely intertwined with its structural and functional organization.

This convergence resonates with a growing body of evidence that synergy and redundancy reflect biologically meaningful principles of neural information processing. Previous work has linked synergistic information to evolutionary cortical expansion, the expression of human-enriched gene expression, synaptic density, and regional neurotransmitter receptor profiles ^1^, suggesting that regional computational propensities reflect systematic variations in underlying cortical circuitry. Importantly, computational studies further suggest that synergy and redundancy may confer distinct, complementary functional properties to information-processing systems. Synergistic information emerges from the joint consideration of interacting elements, thus potentially supporting the integration of distributed information required for higher-level cognition ^18–21^. Redundancy, in contrast, captures information shared across elements, enhancing robustness and ensuring the effective propagation of information ^18,19^, which in turn may support reliable readout ^22,23^.

The significance of this intrinsic organization becomes particularly apparent when examining how information-processing operations are expressed during active cognition. We previously identified a posterior-to-anterior progression along the right auditory ventral stream that encompassed representations of acoustic features to more abstract representations of communicative intent ^5^. Here, we found that this representational hierarchy is accompanied by a spatial gradient of increasing synergistic integration. Moreover, the operational gradient mirrored the underlying biological organization of the cortex, with greater integration in regions characterized by longer intrinsic neural timescales, lower intracortical myelin, and greater cortical thickness. These findings suggest that the intrinsic properties of cortical regions may constrain the information-processing operations they preferentially express during cognition. More broadly, they point to a correspondence between representational hierarchy and operational organization: the progression toward increasingly abstract representations is accompanied by changes not only in what neural populations encode but also in how information is processed and integrated. Thus, the convergence of computational, temporal, and microstructural hierarchies observed across the cortex at rest is recapitulated within a cortical pathway engaged in active cognition.

This correspondence raises the possibility that representational abstraction may have a characteristic operational signature. The transformation of acoustic cues into abstract linguistic representations requires integrating information across dimensions and processing stages, and synergistic operations provide a formal description of information that becomes available through the joint consideration of interacting neural signals. However, abstraction and synergy are not equivalent; synergistic information processing does not necessarily produce abstract representations, nor does abstraction necessarily require a particular ΦID operation. Our findings instead establish that, within the right STG, a previously characterized representational hierarchy is associated with a shift in the balance between integrative and differentiating operations. These findings provide a framework for investigating whether similar correspondences characterize other cortical hierarchies in which sensory information is transformed into increasingly invariant or behaviorally relevant representations.

The broader ΦID repertoire revealed that speech perception recruits distinct operational profiles across neural frequency bands. Gamma-band dynamics were characterized by reduced synergistic storage alongside enhanced integration and differentiation, consistent with the dynamic turnover of synergistic information. In contrast, alpha-band dynamics preferentially supported the bidirectional information transfer between posterior and anterior STG. Notably, both frequency regimes exhibited directional asymmetries in information copying and erasure, favoring the preservation and copying of information associated with the anterior STG. These dynamics suggest that frequency-specific neural dynamics may support complementary aspects of information processing, with gamma preferentially associated with transformations of informational structure and alpha with its redistribution across cortical regions.

This distinction is particularly relevant to hierarchical models of auditory processing, which describe a progressive transformation from acoustic features toward increasingly abstract representations along the ventral auditory pathway ^24,25^. Although this progression is often conceptualized as a hierarchy of successive transformations, our results suggest that the underlying information-processing dynamics involve interactions extending beyond a strictly feedforward sequence. Thus, processing streams, such as the right auditory ventral stream, may be characterized not simply by changes in representational complexity, but by a dynamic interplay between information integration, redistribution, and potentially feedback-like interactions across cortical levels.

Perhaps the most consequential implication of our findings concerns the organization of the information-processing operations themselves. Although individual ΦID atoms describe distinct information transformations, their expression during speech perception was not independent. Instead, the dominant dimensions of information-processing dynamics captured coordinated patterns that cut across ΦID operational classes, revealing a low-dimensional organization of these operations. These operational configurations largely departed from the organization observed at rest and exhibited remarkable consistency across individuals. Thus, active cognition is associated not merely with changes in the magnitude of individual operations, but with a reproducible organization of their joint expression. In this respect, our findings echo a central insight from neural population dynamics: the functional significance of neural activity may best be captured by the coordinated, low-dimensional patterns expressed by neural populations ^26,27^. By analogy, the computational significance of information-processing operations may lie less in their individual expression than in the coordinated configurations they form.

Critically, this organization was systematically related to behavior. Individual differences in operational configuration measures were associated with perceptual sensitivity, evidence accumulation, decision thresholds, and categorization accuracy. Moreover, incorrect perceptual decisions were accompanied by deviations from the low-dimensional operational structure associated with successful perception. Together, the results establish a link between the coordinated organization of neural information processing operations and behavior, suggesting that operational configurations constitute a meaningful level of analysis for understanding cognitive function.

The reproducibility and behavioral relevance of these operational configurations raise the possibility that they constitute characteristic signatures of cognitive processing. As such, these signatures may reflect constrained patterns of information-processing dynamics shaped by cortical architecture, task demands, and neural frequency regimes. Whether comparable configurations generalize across cognitive domains, remain stable across repeated observations, or change with learning and development remains to be established. Nevertheless, this framework opens new avenues for investigating cognitive variability and dysfunction. Alterations in neural computation may involve not only changes in individual information-processing operations, but also changes in their collective organization.

Together, our findings indicate that cognition is supported by the coordinated expression of information-processing operations within an intrinsically organized cortical system. The current work links cortical architecture, frequency-specific information dynamics, and behavioral performance, and establishes operational configurations as a promising level of description for investigating how neural systems transform information to support cognition and behavior.

## Methods

The present study is based on previously acquired behavioral and MEG data we collected during a speech perception experiment. The original study, which investigated the hierarchical processing of pitch during speech perception, has been published ^5^ (**Fig. 1G**). The dataset is publicly available ^28^. Here, we extend the analysis of these data to characterize the computational organization of neural information processing, as an intrinsic feature of the cortical architecture and as a dynamic process engaged during active cognition.

### Participants

The dataset includes data from 34 healthy participants (mean age = 23.05 +/- 3.03; 17 males) who are right-handed, non-musicians, native speakers of French, have normal hearing, and report no past or current neurological or severe psychiatric disorders. The study was approved by the cantonal ethics committee of Geneva (approval number: 2023-0455) and conducted according to the principles defined in the Declaration of Helsinki.

### Stimuli

Stimuli were constructed as four continua in a 2×2 design crossing lexicality (lexical vs. nonlexical) with speaker gender (female vs. male). Each continuum was generated by morphing the f0 contour of a French word (*une mandarine*) and pseudoword (*une mombarile*) between a prototypical question and a prototypical statement. The pseudoword was generated from the phonological properties of the lexical item using a pseudoword generator ^29^. We then used Amazon Polly’s neural text-to-speech engine to synthesize eight prototypical stimuli (female voice: Léa; male voice: Rémi; 24 kHz; 16-bit). In Praat ^30^, we adjusted syllable durations to produce a total duration of 750 ms, with target durations of 200, 170, 130, and 250 ms across the four syllables. We then used ProMo ^31^ to morph f0 contours across seven equally spaced steps, from a prototypical question to a prototypical statement. The point at which f0 contours was set to 370 post stimulus onset across all stimuli. The resulting continua were resynthesized using the overlap-add algorithm. A 10ms onset and offset ramp was added to all stimuli and they were normalized to 70 dB. The final stimulus set comprised four continua of seven stimuli each, yielding 28 unique stimuli (see **Fig. 1F** for an example stimulus). Note that all analyses presented in this manuscript collapse across lexicality and speaker conditions.

### Task

Participants completed eight blocks of trials. Each unique stimulus was presented six times per block, resulting in 48 presentations per stimulus and 1344 trials in total. Sixteen additional catch trials were included in each block. Participants sat in front of a monitor and classified each stimulus according to its sentence type (question vs. statement) by responding with a button box using the index and middle fingers of the right hand. The assignment of response buttons to the sentence type categories was counterbalanced using two alternative mappings. On catch trials, participants responded with a third button as fast as possible. To reduce movement-related artifacts in the MEG signal, responses were delayed until the fixation cross changed color from its initial state to green. The duration of this response delay varied randomly between 400 and 600 ms in 20 ms increments. Response timeout was 2000 ms. The ITI was jittered between 600 and 800 ms in 20 ms increments. Stimuli were delivered binaurally at a comfortable level through MEG-compatible tube phones (Natus Nicolet EMG TIP-300) attached to foam plugs ear inserts (ER3-14A). The experiment was programmed and administered using E-Prime 3.0. Prior to the task, participants completed a resting state measurement, consisting of three minutes eyes open and eyes closed each.

### MEG acquisition

MEG was continuously recorded using a 306-channel whole-head planar gradiometer system in a magnetically-shielded room (MEGIN Triux neo; 102 magnetometers, 204 gradiometers; sampling rate = 1 kHz). During acquisition, the data were filtered online using a 0.1-330 Hz bandpass and a 50 Hz notch filter. Head position and movement were monitored continuously using five electromagnetic head position indicator (HPI) coils attached to each participant’s head. Before recording, the locations of the coils were digitized relative to the nasion and bilateral preauricular points using a Polhemus Fastrak 3D digitizer and MEGIN software (v4.13.12). These measurements supported subsequent head movement correct, alignment of head position across participants, and co-registration of the MEG data with each participant’s structural MRI.

### MEG preprocessing

MEG preprocessing was done in MNE Python (v1.8.0) ^32,33^. Environmental and sensor noise as well as head movements were corrected for using spatio-temporal signal-space separation (tSSS) and Maxwell filtering. Empty-room recordings from the acquisition site were used to derive projectors, including a projector targeting a 16.7 Hz artifact associated with the local 15-kV AC railway electrification system. The data were subsequently bandpass-filtered between 0.1 and 50 Hz and notch-filtered at 50 Hz and harmonics using one-pass, zero-phase, non-causal filters with a 6-dB/octave roll-off. Cardiac and ocular artifacts were identified using independent component analysis (ICA) ^34^. ICA was fitted to data filtered between 1 and 50 Hz, and the resulting components were then removed from the original dataset. Finally, the task data were segmented into epochs spanning -200 to 1000 ms relative to stimulus onset and resampled to 250 Hz. Resting state data were segmented into epochs of 2000 ms.

### MRI acquisition and reconstruction

We acquired a T1-weighted 3D volume MR image using a Siemens Magnetom Prisma 3T scanner (repetition time = 2300 ms, echo time = 2.25 ms, flip angle = 8°, slice thickness = 1 mm, matrix size = 256×256). We used FreeSurfer (v7.4.1) to reconstruct T1 images. For one MRI-incompatible participant we use the standard *fsaverage* template for all further analyses.

### Source localization

We first co-registered participants’ structural images and headposition with the MEG data. We then used a dynamic statistical parametric mapping (dSPM) inverse solution to source-localize task and resting state epochs. We computed a noise covariance matrix on 5 minute-long empty-room recordings for which the best estimator was determined based on log-likelihood and cross-validation ^35^. Using a 1-layer boundary element model, we then created a surface source space with 20484 vertices (10242 per hemisphere). We computed the forward solution with a minimum distance of 5 mm from the inner skull and created the inverse operator using a depth weighting of 0.8 and a loose dipole fitting of 0.2, which resulted in a noise-normalized minimum-norm estimate. Finally, we morphed source estimates to *fsaverage*.

### Integrated information decomposition

We used *Integrated Information Decomposition* (ΦID) to quantify the brain’s information dynamics (**Fig. 1A-C**). ΦID decomposes the information shared between the past and future states of a system - the time-delayed mutual information (TDMI) - into redundant, unique, and synergistic information ^2^:

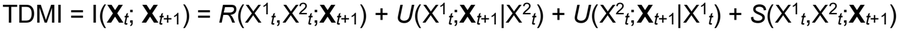

We consider a system in this instance to be two brain regions and their corresponding MEG time series. In such a system, there are 16 unknowns. These unknowns are information atoms corresponding to redundant (*r*), unique (*x*/*y*), and synergistic (*s*) information evolving from the past to the future: *rtr, rtx, rty, rts, xtr, xtx, xtx, xts, ytr, ytx, yty, yts, str, stx, sty, sts*. ΦID specifies a linear system of 15 equations to solve for these 16 information atoms. This requires an additional constraint. Here, we specify the redundancy between **X**_*t*_ and **X**_*t*+1_, which we compute using the notion of a common change in surprisal (CCS) ^36^, i.e. the part of mutual information where both sources reduce the uncertainty of a target in the same direction. We applied ΦID to both resting state and task MEG data as described below. All analyses were performed using the *integrated-info-decomp* library (https://imperial-mind-lab.github.io/integrated-info-decomp/) ^1,2^.

#### Latent information-processing capacities: synergy-redundancy gradient

We first applied ΦID to broadband resting state data (**Fig. 1CD**). For each participant, we extracted source-localized time series for each of the 360 labels of the *HCP-MMP1* parcellation ^37^, using the first right-singular vector of a singular value decomposition as the representative label time course. We computed ΦID on these time series for each unique pair of cortical regions, shifting by 100 ms to create past and future states. This time shift was chosen to ensure comparability with the task data (see below; **Fig. S1**). ΦID yielded numerical estimates (in nats) for each of the 16 information atoms. We then quantified each cortical region’s latent capacity for synergistic and redundant information processing by computing a rank-based synergy-redundancy gradient ^1^. To do this, we first calculated the nodal strength of each ROI as the sum of all its values of pairwise computed temporally persistent redundancy (*rtr*) and synergy (*sts*) information atoms in the group-averaged 360×360 matrices. For each matrix separately, we then ranked all ROIs based on their nodal strength before subtracting each region’s redundancy rank from its synergy rank. This yielded a whole-brain gradient where negative values indicate a latent capacity for redundant information processing and positive values a propensity for synergistic information processing (**Fig. 1D**).

#### Information dynamics underlying speech perception

We applied ΦID to the task data described above (**Fig. 1CGHI, Fig. 2**&**3**). For each participant and trial, we extracted source-localized time series for the right pSTG and aSTG, using the first right-singular vector of a singular value decomposition as the representative label time course. The labels for the pSTG and aSTG were created by generating a circular label with a radius of 15 mm in source space along the gray-white matter (**Fig. S3**). The seeds for these labels were the peak vertices associated with sensory and abstract representations of pitch identified in our previous work ^5^. For ΦID computation, we defined the past as the time window associated with the peak of sensory representations (i.e., 500-600 ms post stimulus onset) and the future as the time window associated with abstract representations (i.e., 600-700 ms post stimulus onset) (**Fig. 1G**). We applied ΦID to broadband as well as to MEG data filtered to the alpha (8-13 Hz) and low gamma (30-50 Hz) frequency bands (see below). Filtering was done using one-pass, zero-phase, non-causal bandpass filters (roll-off 6 dB/octave). Only correct trials were used for further analyses. We similarly used ΦID to decompose the neural dynamics between pSTG and aSTG *at rest* (broadband), using the same labels and extraction method and defining the past and future by shifting the time series by 100 ms, equivalent to the task data analysis.

#### Operational dynamics of the right STG

To compute the operational dynamics of the right STG during speech perception, for each participant and task trial, we extracted the source-localized time series for each vertex of the right auditory association cortex label from the *HCP-MMP1_combined* parcellation ^37^. We then sorted these vertices and their time series according to their position along the posterior-to-anterior axis (MNI y-axis), computing ΦID for each neighboring pair on this axis. Identical to the ΦID computation above, we defined the past as the time window associated with the peak of sensory representations (i.e., 500-600 ms post stimulus onset) and the future as the time window associated with abstract representations (i.e., 600-700 ms post stimulus onset).

We then extracted the information atoms associated with integration (*rts, xts, yts*) and differentiation (*str, stx, sty*). To quantify the operational tendencies of the right STG during speech perception, we then computed the normalized ratio between integration and differentiation. To assess whether this ratio shows a spatial pattern, we performed a linear regression, quantifying the strength and direction of this relationship using Pearson’s correlation coefficient (*r*) (**Fig. 1H**). Statistical significance was determined using a two-sided test of the regression slope against zero.

### Linking operational dynamics to markers of cortical organization

We used the *Neuromaps* toolbox (v.0.0.6) ^38^ to relate the whole-brain synergy-redundancy gradient to established functional and structural features of cortical organization (**Fig. 1DE**). These features encompassed 1) the sensory-association mean rank axis ^39^, which reflects a macroscale gradient of cortical organization from primary sensory and motor regions to higher-order association areas, integrating anatomical and functional properties; 2) the MRI T1w/T2w ratio ^37^ as a proxy for intracortical myelin content; 3) cortical thickness ^37^, defined as the difference between pial and white matter surfaces; 4) and MEG intrinsic neural timescales ^40,41^, which reflect the temporal persistence of regional neural activity as inferred from its power spectral density. We extracted the whole-brain maps of these features, resampling the data from the original *fsLR* surface to the *fsaverage* surface (target density = 10,000 per hemisphere). We then correlated each of these maps to the synergy-redundancy gradient, correcting for spatial autocorrelation by using spatial null models to generate non-parametric *p*-values. Spatial null models were created using the Alexander-Bloch method ^42^, which applies random rotations to data projected onto a spherical surface to generate a null distribution. We used Spearman’s *ρ* as the correlation metric.

Similarly, to relate the operational dynamics of the right STG during active cognition to its structural and functional organization, we used the right auditory association cortex label from the *HCP-MMP1_combined* parcellation ^37^ to extract values of myelin content, cortical thickness, and intrinsic neural timescales. We then performed linear regressions to relate these values to the integration/differentiation ratio described above, quantifying the strength and direction of this relationship using Pearson’s correlation coefficient (*r*) (**Fig. 1HI**). Statistical significance was determined using a two-sided test of the regression slope against zero. The resulting *p*-values were corrected for multiple comparisons using the False Discovery Rate (FDR) procedure.

### Spectral analysis

To characterize task-related changes in oscillatory activity, we compared power spectral density (PSD) between resting state and task epochs (**Fig. 2B**). PSD was estimated using the multitaper method with a maximum frequency of 50 Hz. Spectral power from MEG gradiometers was converted to decibels (dB) and averaged across epochs, sensors, and frequencies within the alpha (8-13 Hz), beta (13-30 Hz), and gamma (30-50 Hz) frequency bands. For each participant, task-related power changes were quantified as the difference between task and resting-state power. These differences were assessed using two-sided one-sample *t*-tests against zero across participants, separately for each frequency band. The resulting *p*-values were corrected for multiple comparisons using the FDR procedure.

### Decoding analyses

We performed two sets of decoding analyses to investigate whether 1) speech perception alters the brain’s intrinsic information-processing dynamics (**Fig. 2A**) and 2) these dynamics exhibit frequency-specific configurations (**Fig. 2E**). First, to quantify the discriminability of resting-state and task-related activity, we trained classifiers to on a subset of each participant’s trial-wise ΦID decompositions (i.e., all 16 information atoms) and tested their ability to predict cognitive state (rest vs. task) on unseen data. Second, to investigate frequency-specific differences, we trained classifiers on either a subset of the full ΦID decomposition or individual atoms corresponding to distinct information-processing operations and tested their ability to predict frequency band (alpha vs. gamma) on unseen data. For the latter, individual atoms were retained as separate features rather than averaged into a single operation-level measure. All analyses were implemented in Python (v3.12.7) using scikit-learn (v1.8.0). Classification was performed using a linear support vector classifier (SVC; C = 1) with a five-fold stratified cross-validation repeated 100 times (i.e. 500 splitting iterations). Decoding performance was quantified using Receiver Operating Characteristic Area Under the Curve (ROC-AUC) as the scoring metric.

### Principal component analysis

To investigate whether information-processing operations vary independently or form coordinated configurations, we performed principal component analysis (PCA) on trial-wise ΦID decompositions during speech perception using *scikit-learn* (v1.8.0) (**Fig. 3A-D**). Analyses were conducted separately for each participant and frequency band (alpha and gamma), including only trials with correct behavioral responses. Prior to PCA, the 16 information atoms were standardized, yielding zero-mean, unit-variance features. For each participant and frequency band, we extracted principal component (PC) scores, loadings, and explained variance ratios to characterize the dominant patterns of covariation among information atoms.

To assess the consistency of identified configurations across participants, PC loadings were sign-aligned to the corresponding group-mean loading vector to account for the arbitrary sign of PCA components. We subsequently quantified interindividual similarity by computing the cosine similarity between PC loading vectors for all pairs of participants, with values ranging from 0 (orthogonal configurations) to 1 (identical configurations) (**Fig. 3B**).

### Configurational fidelity

We operationalized configurational fidelity in two ways. The first approach makes use of the logic of representational similarity analysis ^43^. For each participant, we computed a (dis)similarity matrix for correct and incorrect trials on the basis of their respective ΦID decompositions (metric = correlation distance). We then quantified their (dis)similarity using cosine distance (**Fig. 3FG**). These distances were used in the correlation analyses detailed below (**Fig. 3I**). This was done separately for the ΦID decompositions associated with the alpha and gamma bands.

The second approach examines the behavioral relevance of the identified configurations by projecting trials with incorrect behavioral responses into the PCA space defined by correct trials (**Fig. 3E**). Analyses focused on the first four PCs, which collectively explained ∼80-90% of the variance. Separately for each participant and frequency band, we computed the centroids of correct and incorrect trials in this four-dimensional space. We quantified their multivariate separation using Mahalanobis distance, with the covariance matrix estimated from correct-trial PC scores using Ledoit-Wolf shrinkage regularization. The resulting distances quantified deviations of incorrect-trial configurations from those associated with correct performance and were subsequently used in correlation analyses with behavioral measures described below (**Fig. S10**).

### Behavioral analysis

To quantify the steepness of the psychometric function (**Fig. 3G**), we fitted logistic regression models to each participant’s behavioral responses. The resulting slope coefficients were exponentiated to obtain odds ratios and subsequently entered into correlation analyses (see below).

We modelled the cognitive processes underlying the decision making required in the speech classification task using drift diffusion models (DDMs) ^44^. DDMs characterize the decision-making process using four parameters, two of which were extracted for use in the correlation analyses described below: 1) the drift rate (*v*), which is defined as the mean amount of information an individual can accumulate per time unit and reflects perceptual sensitivity; 2) and the threshold (*a*), which is the amount of information a person needs to accumulate to make a decision and thus expresses the level of caution.

We estimated *v* and *a* using *dockerHDDM* (v1.01), a hierarchical Bayesian estimation ^45^. Model fitting assumed an outlier probability of 5% ^46,47^. Posterior distributions of model parameters were estimated using Markov Chain Monte Carlo (MCMC) sampling with 5’000 samples (100 samples as burn-in). We extracted participant-specific estimates of *v* and *a* for further analysis (see below; **Fig. 3I**).

### Correlation analyses

We ran a series of linear regressions to test whether the fidelity of operational configurations is linked to successful speech perception (**Fig. 3I**). The outputs of each operationalization of configurational fidelity were related to the following behavioral measures: response accuracy, response times, slope steepness, threshold, and drift rate. The strength and direction of these relationships were quantified using Pearson’s correlation coefficient (*r*). Statistical significance was determined using a two-sided test of the regression slope against zero. The resulting *p*-values were corrected for multiple comparisons using the FDR procedure.

### Validation of task data

We validated the task data in two ways. First, to assess whether the observed information dynamics during speech perception exceeded those expected from the spectral properties of the underlying neural signals, we recomputed ΦID on phase-randomized surrogate time series ^1^. For each time series, we performed a Fourier transform, retained the original Fourier amplitudes, and replaced the phase spectrum with uniformly distributed random phases. The surrogate time series were then reconstructed using the inverse Fourier transform. This procedure preserves the original power spectrum and autocorrelation while disrupting the temporal phase structure of the signals. We then calculated the difference between empirical and surrogate ΦID values for each information atom. To assess whether these differences deviated systematically from zero at the group level, we performed two-sided sign-flipping permutation tests (n = 5000), randomly inverting the sign of each participant’s difference and comparing the observed group mean with the resulting null distribution (see **Fig. S4**).

Second, we used the same non-parametric approach to test whether ΦID values during speech perception were significantly different from those observed at rest for each information atom (see **Fig. S5**). For both approaches, we corrected for multiple comparisons using the FDR approach.

## Glossary

Intrinsic computational architecture: The spatial organization of regional information-processing propensities, as characterized from resting-state neural dynamics
Intrinsic neural timescales: The characteristic timescales over which fluctuations in neural activity remain temporally correlated, commonly estimated from the decay of their autocorrelation function. Longer timescales indicate more persistent neural dynamics, whereas shorter timescales reflect more rapidly fluctuating activity
Information-processing operations: Distinct forms of information transformation and propagation over time, quantified by ΦID and classified into storage, transfer, integration, differentiation, copy, and erasure (see **Fig. 1AB**)
Information-processing propensities: The characteristic tendencies of neural regions to preferentially express particular information-processing operations, such as persistent synergy or redundancy, as inferred from their information dynamics
Operational repertoire: The full set of distinct information-processing operations distinguished by the ΦID framework
Operational profile: The pattern of relative expression of different information-processing operations within a neural system and under a particular cognitive state
Operational configuration: The coordinated, multivariate organization of information-processing operations within a particular neural system and under a particular cognitive state
Configuration fidelity: The degree to which an operational configuration conforms to a reference configuration associated with successful perception

## Author contributions

**C.O**. Conceptualization, Methodology, Formal analysis, Investigation, Writing - Original Draft, Writing - Review & Editing, Visualization, Funding acquisition. **M.M**. Writing - Review & Editing. **J.O**. Conceptualization, Methodology, Writing - Review & Editing, Supervision, Funding acquisition.

## Data availability

Raw data are available in SWISSUbase LaRS—Language Repository of Switzerland with the identifier https://doi.org/10.48656/se5e-a724. All source data that support the findings of this study will be available on Figshare.

## Code availability

The code used for data analysis will be available on Figshare.

## Additional information

Correspondence should be addressed to Chantal Oderbolz.

