## Supplementary Materials for "Operational configurations link neural information dynamics to behavior"

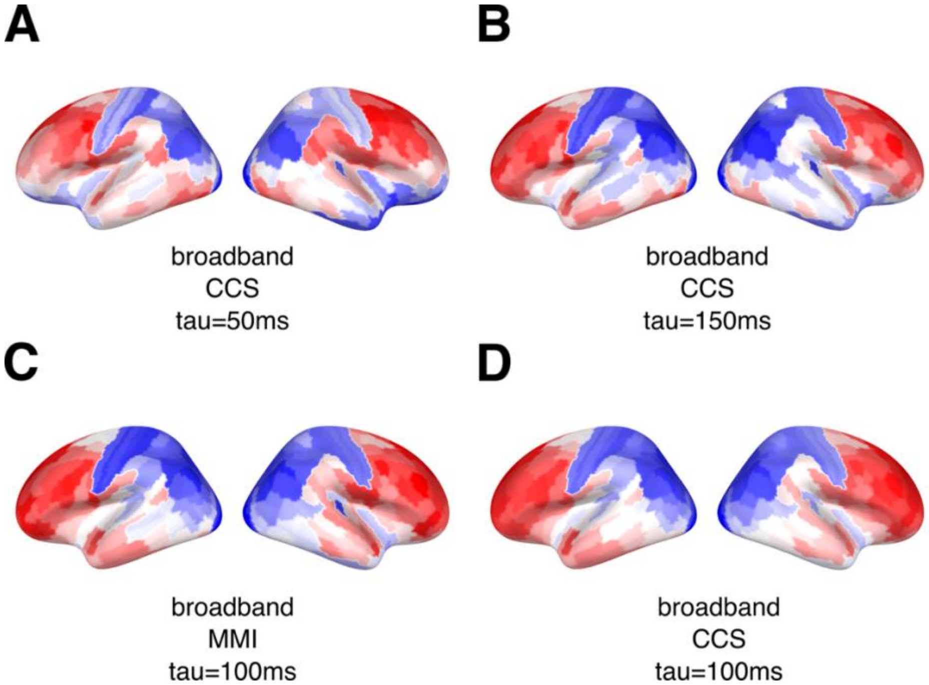


**Figure S1. Robustness of the resting-state computational architecture to parameter choices.** We recomputed the rank-based redundancy-to-synergy gradient derived from resting-state neural activity using alternative ΦID parameters. **(A)** Gradient based on ΦID estimates using a time lag of 50 ms and the common change in surprisal (CCS) redundancy function [2], as in the main text. **(B)** Gradient based on ΦID estimates using a time lag of 150 ms and the common change in surprisal (CCS) redundancy function [2], as in the main text. **(C)** Gradient based on ΦID estimates using the minimum mutual information (MMI) redundancy function [1], with the time lag fixed at 100 ms, as in the main text. Despite these changes in parameterization, the overall spatial organization remains aligned with the original parameters (redundancy function = CCS; tau = 100 ms), with synergy predominating in prefrontal and association regions and redundancy in sensory and motor regions **(D)**.

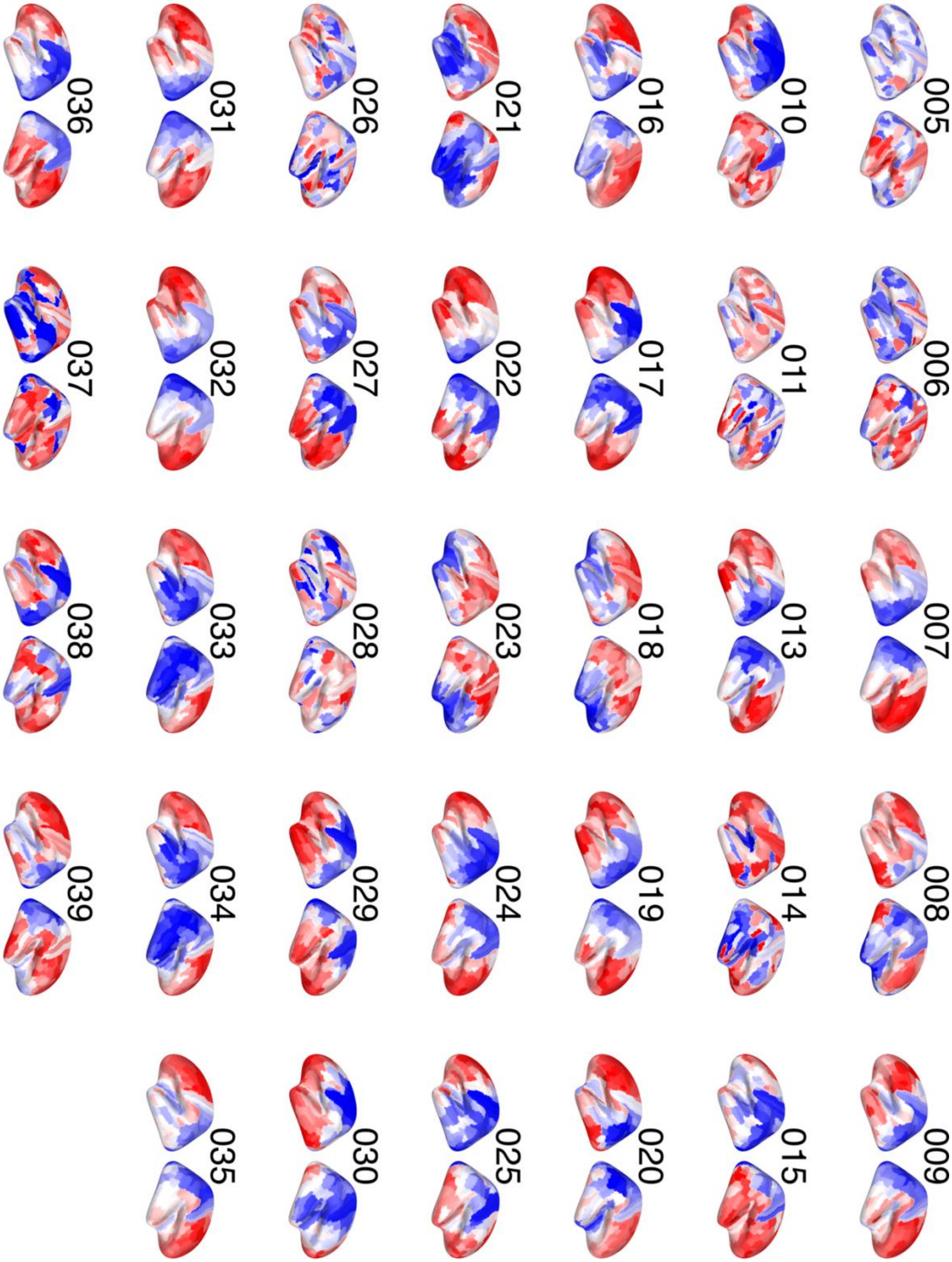


**Figure S2. Robustness of resting-state computational architecture across subjects.** The spatial organization of the computational architecture identified at the group level is largely recapitulated individually. Synergy predominates in prefrontal and association regions and redundancy in sensory and motor regions.

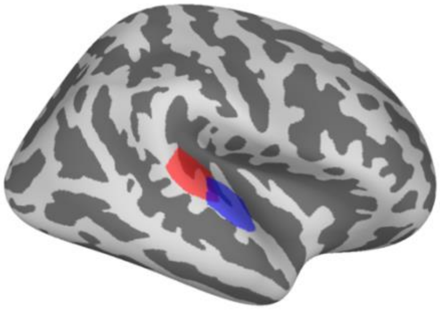

**Figure S3. Posterior and anterior superior temporal gyrus.** For the analysis of the speech task data shown in Figures 2 and 3, we extracted source-localized time series from the right posterior (red) and anterior (blue) superior temporal gyrus. These labels were created by generating a circular label with a radius of 15 mm in source space along the gray-white matter. The seeds for these labels were the peak vertices associated with sensory and abstract representations of pitch we identified in our previous work ([3]; see **Methods**).

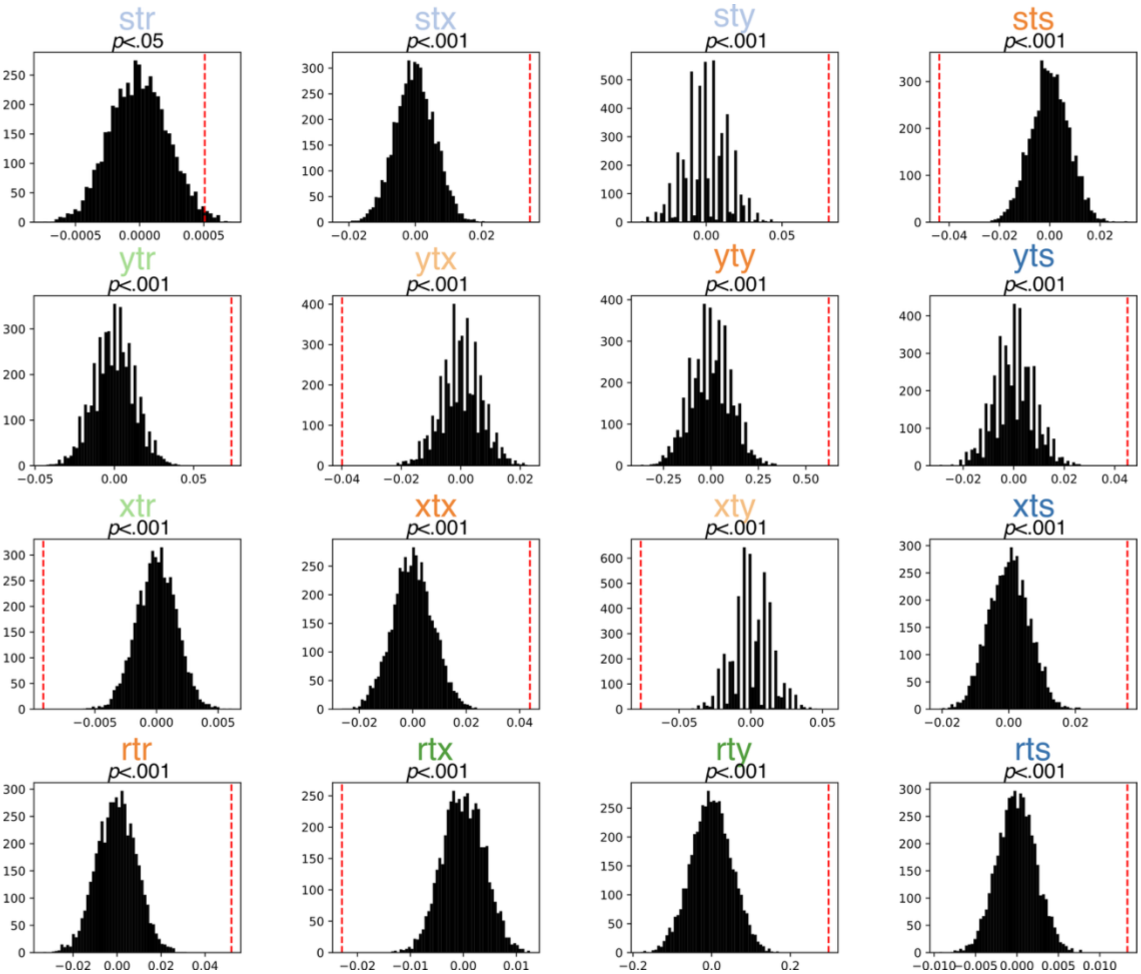


**Figure S4. Validation of broadband task data against phase-randomized surrogate time series.** For each information atom of the ΦID decomposition between pSTG and aSTG during speech perception, we used two-sided permutation tests (n = 5000) to test whether the corresponding values differed significantly from the values obtained from phase-randomized surrogate time series (see **Methods**). Shown here are the results of these permutation tests for each atom, with the null distribution in black and the observed ΦID value in red. The p values shown are False Discovery Rate corrected. This validation analysis shows that the observed information dynamics during speech perception are distinct from those expected from the spectral properties of the underlying neural signals.

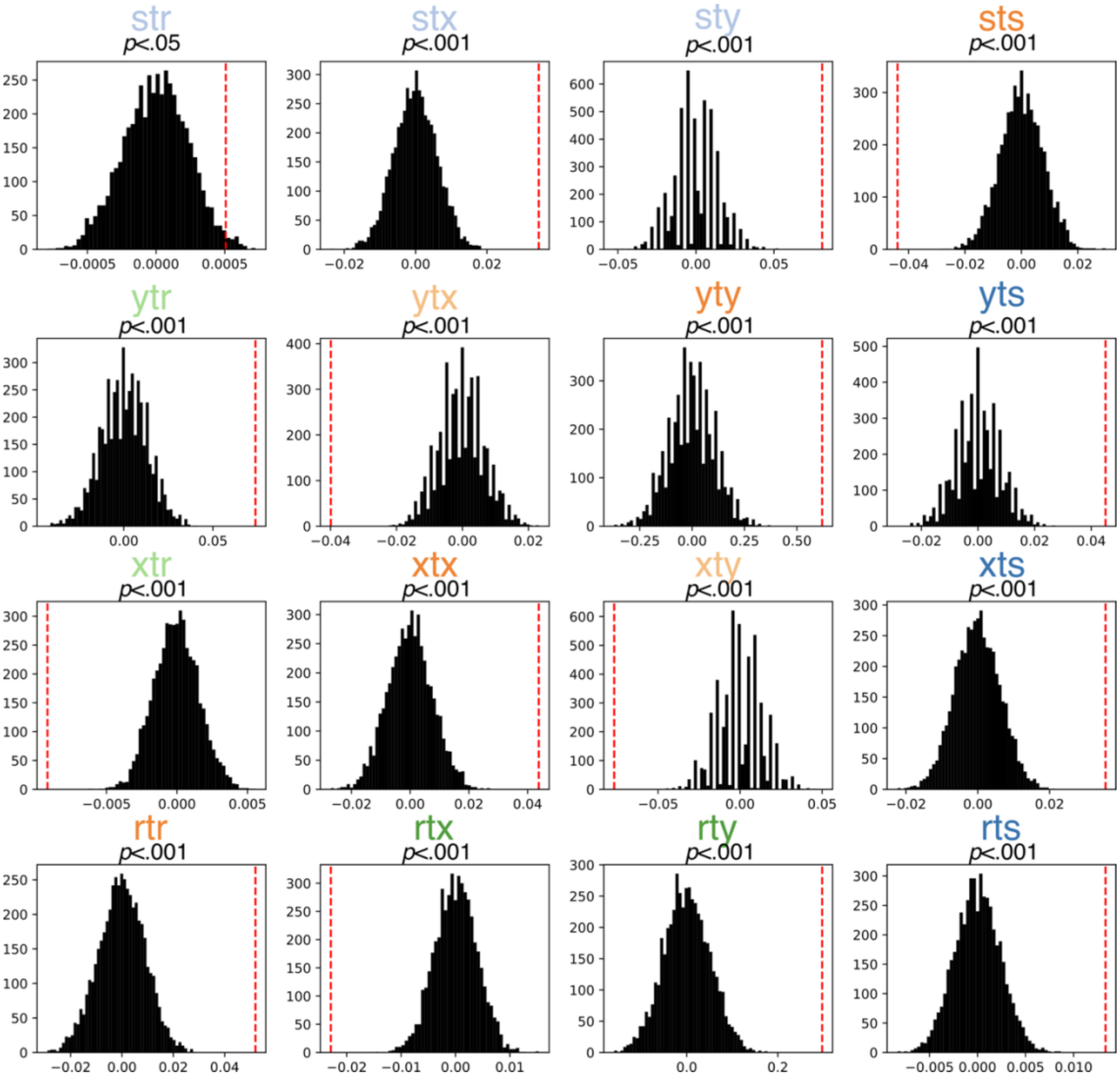


**Figure S5. Validation of broadband task data against resting-state.** For each information atom of the ΦID decomposition between pSTG and aSTG during speech perception, we used two-sided permutation tests (n = 5000) to test whether the corresponding values differed significantly from the values obtained during resting-state (see **Methods**). Shown here are the results of these permutation tests for each atom, with the null distribution in black and the observed ΦID value in red. The p values shown are False Discovery Rate corrected. This validation analysis shows that the observed information dynamics during speech perception are distinct from those at rest.

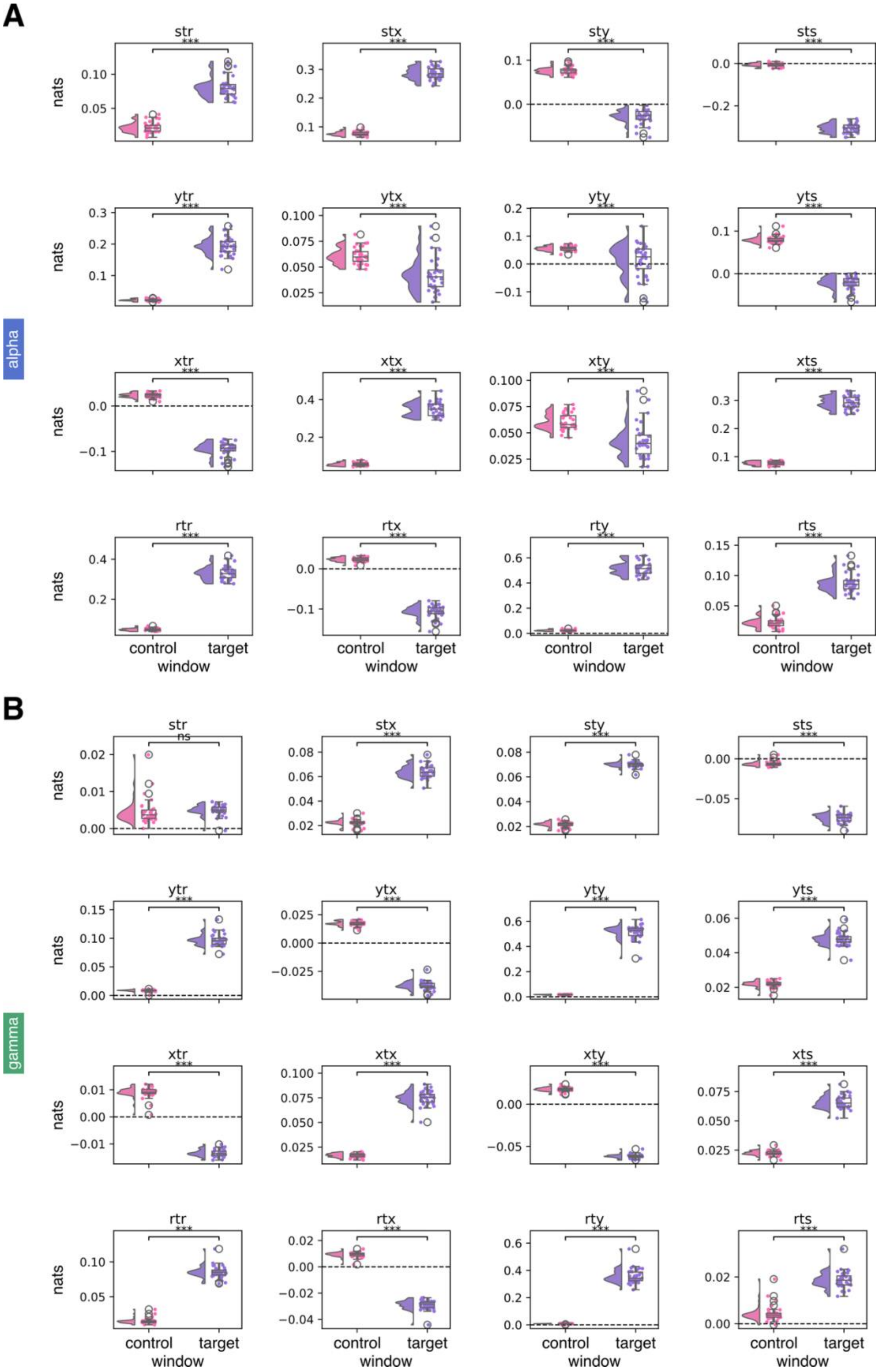

A
alpha
str
***
nats
0.10
0.05
stx
***
0.3
0.2
0.1
sty
***
0.1
0.0
sts
***
0.0
−0.2
ytr
***
nats
0.3
0.2
0.1
ytx
***
0.100
0.075
0.050
0.025
yty
***
0.2
0.1
0.0
−0.1
yts
***
0.1
0.0
xtr
***
nats
0.0
−0.1
xtx
***
0.4
0.2
xty
***
0.100
0.075
0.050
0.025
xts
***
0.3
0.2
0.1
rtr
***
nats
0.4
0.2
control
target
window
rtx
***
0.0
−0.1
control
target
window
rty
***
0.6
0.4
0.2
0.0
control
target
window
rts
***
0.15
0.10
0.05
control
target
window
B
gamma
str
ns
nats
0.02
0.01
0.00
stx
***
0.08
0.06
0.04
0.02
sty
***
0.08
0.06
0.04
0.02
sts
***
0.00
−0.05
ytr
***
nats
0.15
0.10
0.05
0.00
ytx
***
0.025
0.000
−0.025
yty
***
0.6
0.4
0.2
0.0
yts
***
0.06
0.04
0.02
xtr
***
nats
0.01
0.00
−0.01
xtx
***
0.100
0.075
0.050
0.025
xty
***
0.00
−0.05
xts
***
0.075
0.050
0.025
rtr
***
nats
0.10
0.05
control
target
window
rtx
***
0.02
0.00
−0.02
−0.04
control
target
window
rty
***
0.6
0.4
0.2
0.0
control
target
window
rts
***
0.02
0.00
control
target
window

**Figure S6. Comparison of control and target windows during speech perception.** To establish the temporal specificity of the information dynamics associated with the sensory-to-abstract transformation identified in our previous work [3], we computed ΦID between pSTG and aSTG in an early control window (pink) and compared the resulting information atoms with those obtained in the target window (purple). The control window comprised a past interval of 0-100 ms and a future interval of 100-200 ms post stimulus onset; the target window comprised corresponding intervals of 500-600 ms and 600-700 ms. For both alpha **(A)** and gamma **(B)**, two-sided permutation tests ($n = 5000$) assessed whether the group-level difference between windows for each information atom deviated from zero. The null distribution was generated by randomly inverting the sign of each participant’s paired difference. Differences were significant for nearly all atoms (*$p_{FDR} < .05$, ** $p_{FDR} < .01$, ** $p_{FDR} < .001$), with the exception of *str* in the gamma band.

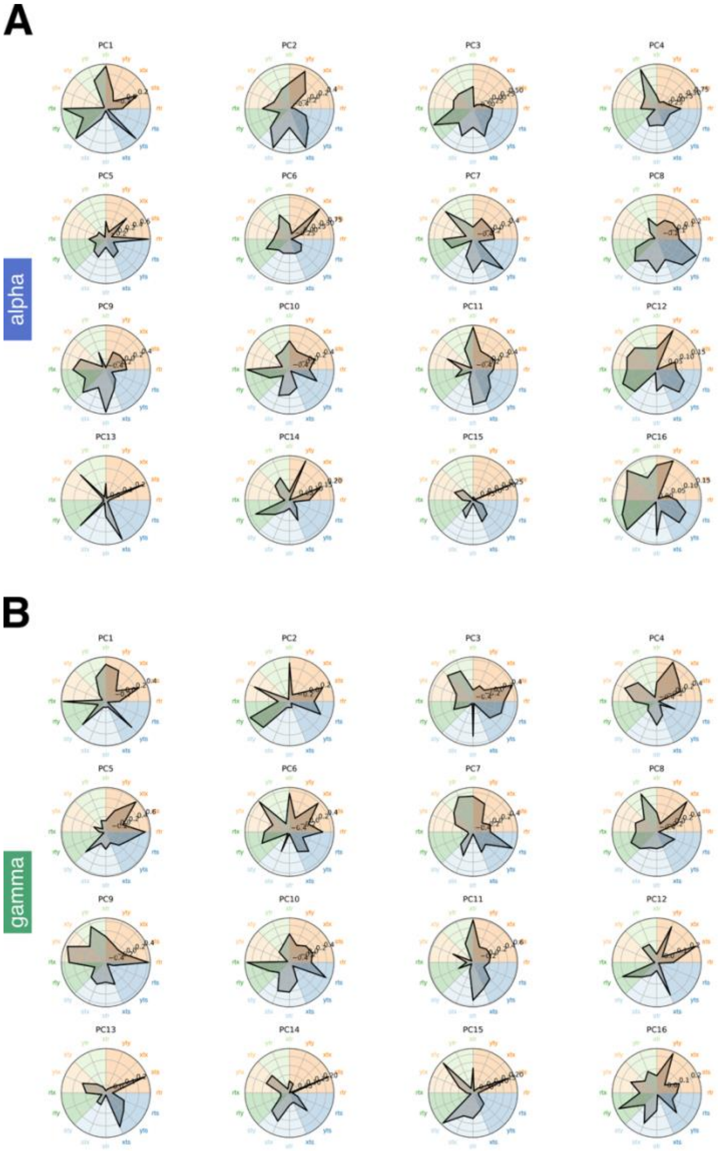


**Figure S7. Polar plot representations of frequency-specific principal component analyses.** Shown here are the group-level loading vectors for each principal component resulting from the dimensionality reduction applied to the ΦID decompositions in the alpha **(A)** and gamma **(B)** frequency bands between pSTG and aSTG during speech perception (see **Methods**; **Fig. 3F**). Information atoms are color-coded by operational class.

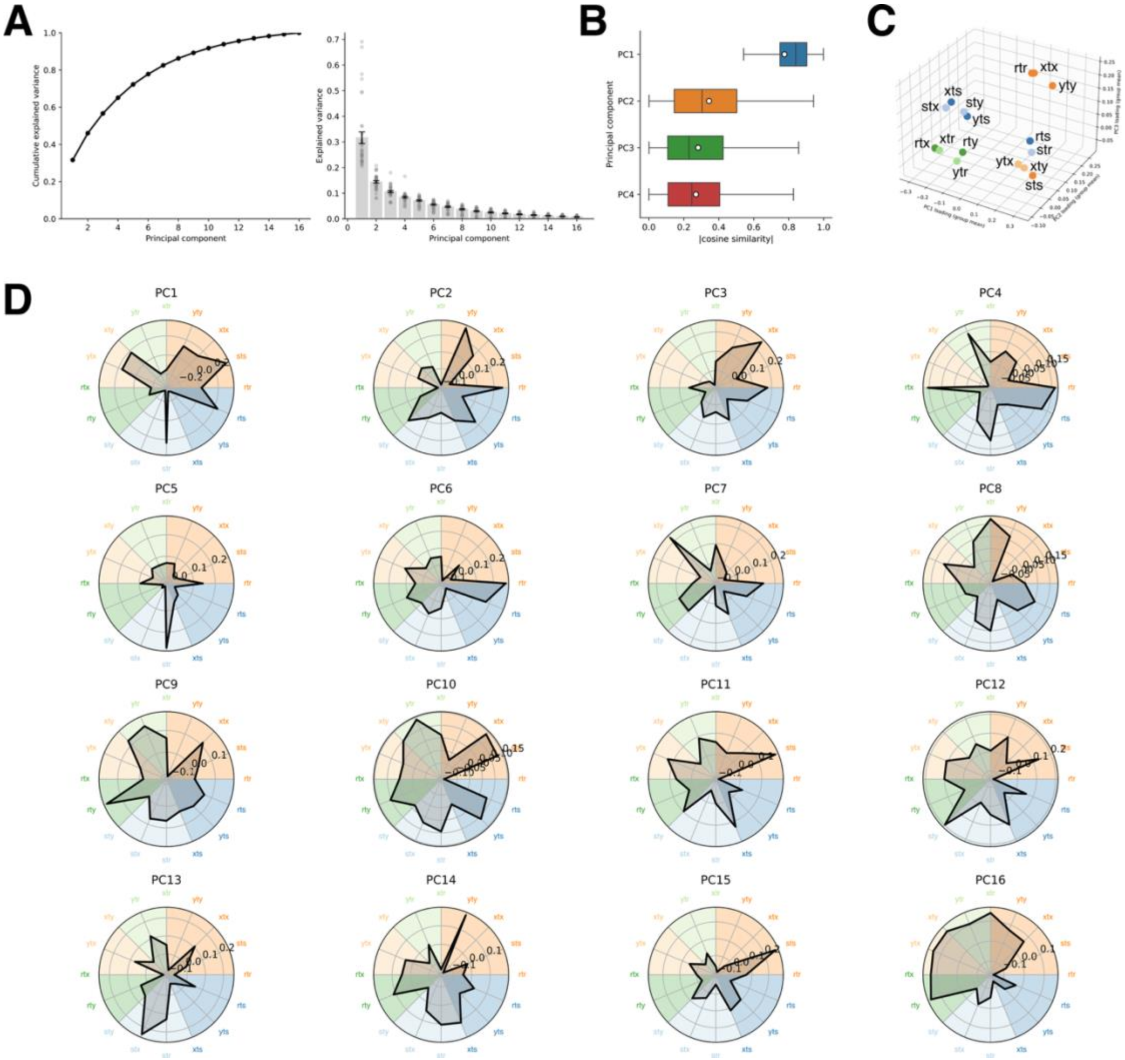


**Figure S8. Reducing the dimensionality of resting-state information dynamics. (A)** We applied the same principal component analysis to the broadband resting-state ΦID decomposition between pSTG and aSTG as we did to the task data (**Fig. 3A-E**). The first four principal components in the resting-state data captured approximately 65% of the variance (left: cumulative explained variance; right: explained variance). This is in contrast to the task data, where the first four components captured ~80-90% of the variance. **(B) Consistency of low-dimensional operational configurations across participants.** We tested how consistent these configurations were across individuals by computing pairwise cosine similarities between corresponding PC loading vectors. This revealed a high similarity only for PC1 while PC2-4 were less consistent across individuals. Together with **(A)**, this suggests that although the operational profiles at rest can be characterized by low-dimensional operational configurations, these configurations are much more idiosyncratic. **(C) Group-level low-dimensional operational configurations.** In stark contrast to the operational configurations evoked during speech perception, which cut across operational classes (**Fig. 3C**), this representation of operational configurations during rest shows information atoms to be approximately grouped by operational class. **(D) Group-level low-dimensional operational configurations represented by polar plots.** Group-level loading vectors for each principal component resulting from the dimensionality reduction applied to the ΦID decomposition of resting-state activity between pSTG and aSTG. Information atoms are color-coded by operational class.

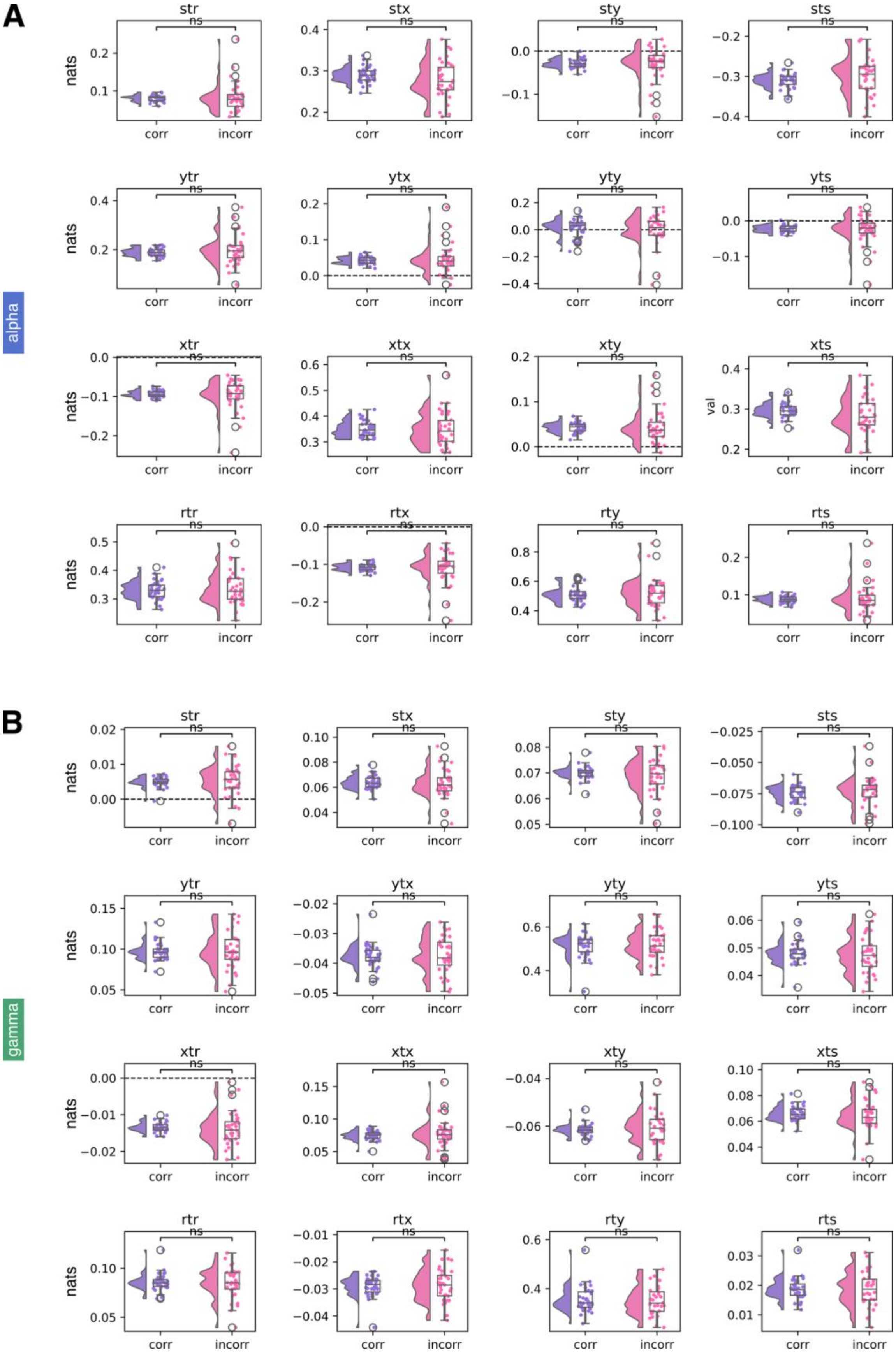

A
alpha
str
ns
nats
0.2
0.1
corr
incorr
stx
ns
0.4
0.3
0.2
corr
incorr
sty
ns
0.0
−0.1
corr
incorr
sts
ns
−0.2
−0.3
−0.4
corr
incorr
ytr
ns
nats
0.4
0.2
corr
incorr
ytx
ns
0.2
0.1
0.0
corr
incorr
yty
ns
0.2
0.0
−0.2
−0.4
corr
incorr
yts
ns
0.0
−0.1
corr
incorr
xtr
ns
nats
0.0
−0.1
−0.2
corr
incorr
xtx
ns
0.6
0.5
0.4
0.3
corr
incorr
xty
ns
0.2
0.1
0.0
corr
incorr
xts
ns
val
0.4
0.3
0.2
corr
incorr
rtr
ns
nats
0.5
0.4
0.3
corr
incorr
rtx
ns
0.0
−0.1
−0.2
corr
incorr
rty
ns
0.8
0.6
0.4
corr
incorr
rts
ns
0.2
0.1
corr
incorr
B
gamma
str
ns
nats
0.02
0.01
0.00
corr
incorr
stx
ns
0.10
0.08
0.06
0.04
corr
incorr
sty
ns
0.08
0.07
0.06
0.05
corr
incorr
sts
ns
−0.025
−0.050
−0.075
−0.100
corr
incorr
ytr
ns
nats
0.15
0.10
0.05
corr
incorr
ytx
ns
−0.02
−0.03
−0.04
−0.05
corr
incorr
yty
ns
0.6
0.4
corr
incorr
yts
ns
0.06
0.05
0.04
corr
incorr
xtr
ns
nats
0.00
−0.01
−0.02
corr
incorr
xtx
ns
0.15
0.10
0.05
corr
incorr
xty
ns
−0.04
−0.06
corr
incorr
xts
ns
0.10
0.08
0.06
0.04
corr
incorr
rtr
ns
nats
0.10
0.05
corr
incorr
rtx
ns
−0.01
−0.02
−0.03
−0.04
corr
incorr
rty
ns
0.6
0.4
corr
incorr
rts
ns
0.03
0.02
0.01
corr
incorr

**Figure S9. Information dynamics of successful and unsuccessful speech perception.** Frequency-specific ΦID decompositions between pSTG and aSTG during speech perception, stratified by trial type (correct vs. incorrect trials). For each atom, we used two-sided permutation tests ($n = 5000$) to test whether the difference between correct and incorrect trials deviated from zero at the group level, randomly inverting the sign of each participant’s difference and comparing the observed group mean with the resulting null distribution. The results for the alpha **(A)** and gamma **(B)** band show that for individual information atoms there are no significant differences between correct (purple) and incorrect (pink) trials. Critically, this suggests that successful speech perception is not driven by a single operation. Rather, as we show in **Fig. 3**, it is the operations’ organization as configurations that differentiates between correct and incorrect trials.

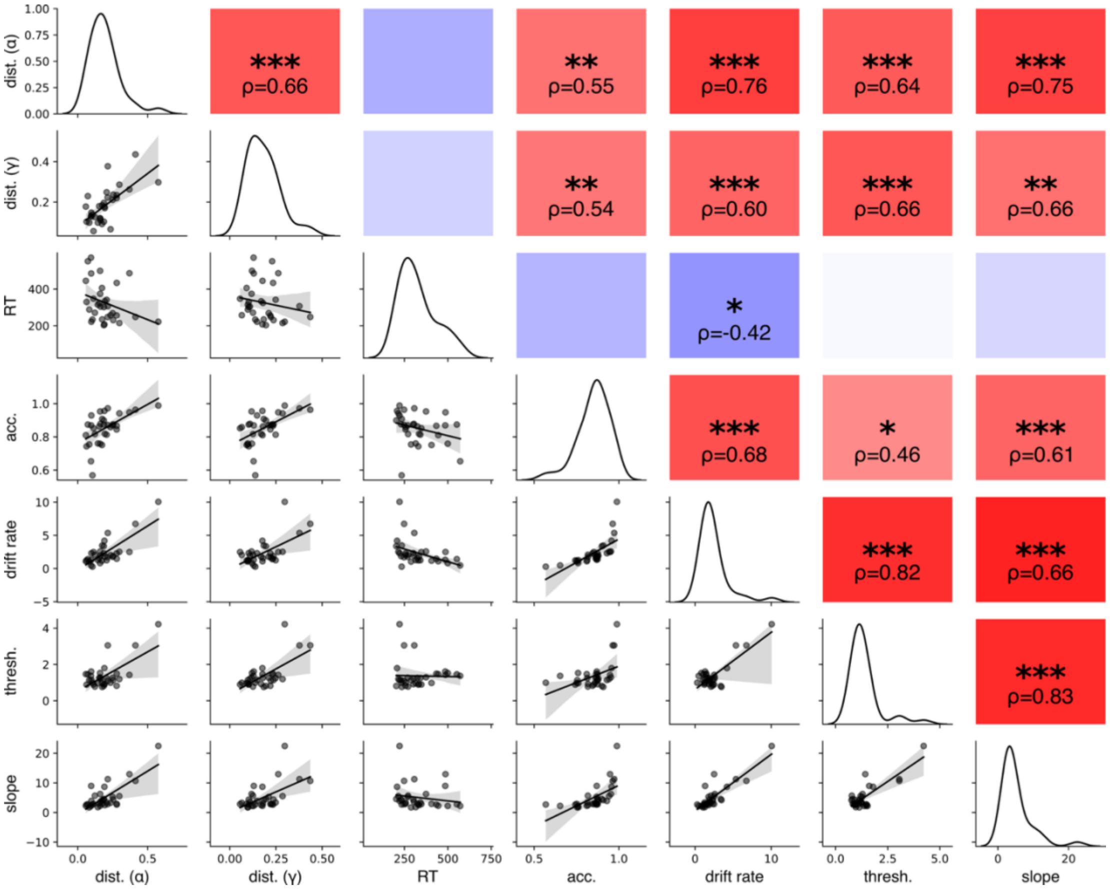


**Figure S10. Configurational fidelity is linked to behavior.** As a way of operationalizing configurational fidelity, we projected incorrect trials into the frequency-specific low-dimensional PCA space defined by correct trials and quantified their deviation using Mahalanobis distance (see **Methods**). Relating these measures of configurational fidelity to different dimensions of behavioral performance shows that the coordinated deployment of information-processing operations is critical for successful speech perception. Shaded areas reflect the 95% bootstrap confidence intervals around the fitted regression lines.
